# Profilin1 depletion promotes epithelial-to-mesenchymal-like morphological transition and invasive progression of ductal carcinoma *in situ*

**DOI:** 10.64898/2026.12.23.776406

**Authors:** Andrew Orenberg, Elizabeth Bazinet, Marissa Dagen, Thomas Jacob, David Gau, Marion Joy, Shikhar Uttam, Partha Roy

**Author notes:** Corresponding author: Partha Roy, PhD, 306 CNBIO, 300 Technology Drive, University of Pittsburgh, Pittsburgh, PA 15219, USA. the author’s present address is Bioengineering, University of Texas at Dallas, TX, USA.

## Abstract

Ductal Carcinoma in situ (DCIS) is an early-stage non-invasive sub-type of breast neoplasm which can progress to invasive ductal carcinoma (IDC). Transforming growth factor beta (TGFβ) signaling-driven epithelial-to-mesenchymal transition (EMT) is a key driver of DCIS-to-IDC progression in human breast cancer. The present study investigates the role of actin-binding protein profilin1 (Pfn1) in DCIS progression. First, by quantitative multiplexed immunohistochemistry of tissue samples representing different stages of disease progression in human breast cancer, we demonstrate that Pfn1 expression is reduced as early as the DCIS stage of breast cancer. Our findings from spatial analyses of Pfn1 expression of the IDC tumor microenvironment suggest that tumor cells with a lower range of Pfn1 expression are better primed for stromal infiltration as individual cells. *In vitro* and *in vivo* studies reveal that triggering Pfn1 depletion promotes an EMT-like morphological transition in DCIS cells. Transcriptomic profiling studies further suggest that loss of Pfn1 promotes a TGFβ-dependent EMT-inducing genetic program in DCIS cells via stimulating P38MAPK activation. Collectively, these findings suggest that Pfn1 downregulation could be an important molecular event for EMT-driven invasive progression of DCIS.

**SUMMARY STATEMENT:** This study shows that downregulation of profilin1, a key regulator of actin dynamics, can trigger EMT-like phenotypic transition in DCIS via augmenting TGFβ signaling.

## INTRODUCTION

Ductal carcinoma in situ (DCIS) is a non-invasive breast neoplasm characterized by clonal proliferation of malignant epithelial cells confined to the ductal system, without basement membrane invasion, and is widely regarded as a non-obligate precursor to invasive ductal carcinoma (IDC) (Cowell et al., 2013). The incidence of DCIS has risen dramatically over the past several decades, largely due to the widespread implementation of screening mammography, now accounting for approximately 20-25% of newly diagnosed breast cancers (Cowell et al., 2013; Sung et al., 2025). Despite increased detection rates, the biological mechanisms governing progression from DCIS to invasive disease remain incompletely understood. The rates of DCIS progression are highly variable in the literature (Chen et al., 2019), which is driven in part by the lack of adequate biomarkers to predict this phenomenon accurately. Efforts to genetically characterize non-invasive and invasive DCIS have identified substantial genomic concordance between DCIS and paired invasive lesions, including shared driver mutations and copy number alterations, making the definition of reliable biomarkers difficult. Additionally, these genetic features have been frequently observed in indolent lesions, further constraining their clinical utility (Wang et al., 2024). A better understanding of the molecular mechanisms of DCIS progression will help us build better risk-stratification tools to help prevent the overtreatment of low-risk lesions and preventable deaths from unrecognized high-risk ones.

Among the molecular events associated with DCIS progression, epithelial-to-mesenchymal transition (EMT) is one of the most consistently implicated in the transition to invasive disease (Wang et al., 2019). EMT is a reversible cellular program in which epithelial cells lose apical-basal polarity and stable cell-cell junctions, such as E-cadherin-mediated adhesion, and acquire mesenchymal traits including motility, invasiveness, and resistance to apoptosis. These changes are driven largely by core EMT transcription factors, including but not limited to Snail, TWIST, and ZEB1, which repress epithelial genes such as E-cadherin and induce mesenchymal genes such as N-Cadherin and vimentin (Lamouille et al., 2014; Wang and Zhou, 2011). One of the most potent upstream inducers of this program is transforming growth factor-β (TGF-β), which signals canonically through receptor-mediated phosphorylation of SMAD proteins and their translocation to the nucleus to regulate EMT-associated gene expression (Wang et al., 2023). TGF-β/SMAD signaling has a context-dependent role in cancer, acting as a tumor suppressor early and promoting invasion and metastasis later, but has been associated with DCIS progression. In co-culture and xenograft models of the *in situ* to invasive transition, TGF-β1 stimulated EMT-associated changes in epithelial cells and altered the behavior of myoepithelial cells (Cecerska-Heryć et al., 2025; Wang et al., 2019). Likewise, patient tissue studies support activation of EMT programs as lesions become invasive: EMT-associated genes are enriched in micro-dissected invasive cancer relative to pure DCIS, and E-cadherin loss together with increased N-cadherin, Snail, TWIST, vimentin, and ZEB1 is evident in IDC but not in DCIS or adjacent normal tissue (Knudsen et al., 2012). Together, these findings indicate that EMT-associated programs increase as DCIS becomes invasive, but the way these programs are executed in DCIS lesions is less defined and may be a key point for pinpointing the regulation of their progression.

EMT ultimately manifests as changes in cell shape, adhesion, and motility, so the actin cytoskeleton is a key point at which upstream signals are converted into invasive behavior, yet relatively few studies have compared actin-binding proteins (ABPs) between DCIS and invasive disease, and those that have reported largely decreased ABP expression as lesions progress. Examples include downregulation of the actin-severing protein gelsolin (GSN) from normal breast to DCIS and IDC in an immunohistochemical study (Asch et al., 1999) with a subsequent study from the same group finding that GSN downregulation correlates with progression to carcinoma (Winston et al., 2001). There are also reports of progressive downregulation of the actin cross-linking protein filamin A (FLNA) across benign, in situ, and invasive epithelium in tissue microarrays (Xu et al., 2010), and lower expression of the tropomyosin gene (TPM4) in patients with IDC than in those with DCIS (Jeong et al., 2017). Functional evidence for ABP-dependent invasion in DCIS models remains sparse. One study found that loss of EFA6B, an ARF6 exchange factor expressed at lower levels in invasive than in situ patient tumors, accelerated invasion of MCF10DCIS.com xenografts, and in mammary epithelial cells the invasion it unleashed depended on Cdc42 signaling through N-WASP and the Arp2/3 complex, which drive invadopodium formation (Fayad et al., 2021). Signaling pathways that regulate the cytoskeleton have also been implicated in progression. In at least one study, Sprouty4 expression was reduced in IDC relative to DCIS patient samples and inversely related to ERK/MAPK phosphorylation. In cell lines, Sprouty4 knockdown in DCIS-derived cells increased ERK/MAPK phosphorylation and invasiveness, whereas overexpression of Sprouty4 in IDC-derived cells reduced ERK/MAPK activity and invasion, reorganized the actin cytoskeleton, and was accompanied by relocation of E-cadherin to the cell surface (Brock et al., 2021). Together, these lines of evidence demonstrate relevance of the actin cytoskeleton and associated proteins/signaling pathways in DCIS progression.

Profilin 1 (Pfn1) is a small, ubiquitously expressed G-actin-binding protein that promotes filament assembly by catalyzing the exchange of ADP for ATP on monomeric actin, rendering the monomer competent for polymerization (reviewed in (Allen et al., 2021)). Pfn1 also utilizes its polyproline interactions to influence which assembly pathways draw on the monomer pool to drive actin assembly. Specifically, Pfn1 restrains Arp2/3-dependent nucleation while promoting Ena/VASP-driven actin assembly (Rotty et al., 2015). Pfn1 also participates in phosphoinositide metabolism, modulating the chemical processes associated with PI(4,5)P_2,_ including PLC-mediated hydrolysis (Goldschmidt-Clermont et al., 1991; Orenberg et al., 2026) and PI3K-mediated production of PI(3,4,5)P_3_ and PI(3,4)P_2_ (Ricci et al., 2024). Although Pfn1 is generally required for cell proliferation and migration, we and others have previously shown that Pfn1 expression is reduced (but rarely ever completely lost) at the protein level in human breast cancer, more prominently in metastatic breast cancer (Ding et al., 2014; Janke et al., 2000). However, Pfn1 is not a classical tumor-suppressor protein since either loss or overexpression of Pfn1 impairs the tumorigenic ability of breast cancer cells (Jiang et al., 2017; Zou et al., 2007). Contrasting Pfn1-dependence for cell migration in most physiological contexts, we showed that silencing Pfn1 expression in MDA-MB-231 (MDA-231 - a post-EMT metastatic breast cancer cell line) cells promotes their migration and invasion utilizing an actin-independent, phosphoinositide-linked mechanism (Bae et al., 2010; Bae et al., 2009). Mouse model studies further revealed contrasting effects of Pfn1 downregulation on the early vs. late steps of breast cancer metastasis, showing that Pfn1-deficient cells have a greater propensity to disseminate from primary tumors but are severely impaired in metastatic colonization ability (Ding et al., 2014). Collectively, these findings suggest that a balanced level of Pfn1 is required for tumor progression in breast cancer.

The current research field on Pfn1 in breast cancer has almost exclusively evolved from prior studies involving highly aggressive IDC cells. Therefore, whether Pfn1 plays any role in DCIS phenotypic transition remains unclear. The present study aims to address this gap utilizing *in vitro*, *in vivo*, and clinical correlative studies.

## RESULTS

### Hypothesis generation from human disease

To correlate Pfn1 expression with different stages of disease progression in human breast cancer, we performed quantitative multiplexed immunohistochemistry (mIHC) of a commercially available tissue microarray (TMA) representing normal human breast, ductal hyperplasia, DCIS, IDC, and invasive lobular carcinoma tissue samples. Specifically, we performed staining for Pfn1, Pfn2 (a closely-related isoform of Pfn that is generally enriched in neuronal cells but is also expressed at a low level in non-neuronal cells), α−smooth-muscle actin (α-SMA – a myoepithelial cell marker), E-cadherin (ECAD), pan-cytokeratin (CK –epithelial/cancer cell marker), CD8 (a marker for cytotoxic T cells) and DAPI (nuclear stain) (**Figure 1A** shows the representative mIHC images of each of these tissue types). Note that this TMA also included a single core with DCIS with early invasion; however, this sample was excluded because of sub-optimal sample size for any meaningful analysis. We observed a clear trend of changes in the expression of Pfn1 (but not Pfn2) in tumor cells (identified as CK+/SMA-/CD8- cells) with the disease progression. Based on the bulk analyses, the mean Pfn1 expression of tumor cells did not appear to be affected at the ductal hyperplasia stage when compared to the same in the epithelial compartment of normal breast tissue. However, the mean values of Pfn1 expression in DCIS-, IDC-, and ILC-associated tumor cells were lower than the normal epithelial cells in breast tissue suggesting that Pfn1 downregulation initiates at the DCIS stage in human breast cancer (**Figure 1B**). Note that the Pfn1 expression difference between DCIS and normal breast tissue sample did not reach statistical significance most likely because of one outlier datapoint in the DCIS group and small sample size. Although ILC does not originate in the duct (and is therefore not directly relevant to the present study), downregulation of Pfn1 expression was found to be most prominent in this subtype of breast cancer. Interestingly, we observed a progressive trend of Pfn1 downregulation in SMA+ myoepithelial cells from normal breast to IDC (**Figure 1C**). Since myoepithelial cells are often discontinuous and attenuated in DCIS, and breaching/loss of myoepithelial cells is a hallmark of DCIS-to-IDC progression, one possible implication of this is finding is that Pfn1 may play a role in maintaining the functional integrity of the myoepithelial compartment of the breast tissue.

**Figure 1.**
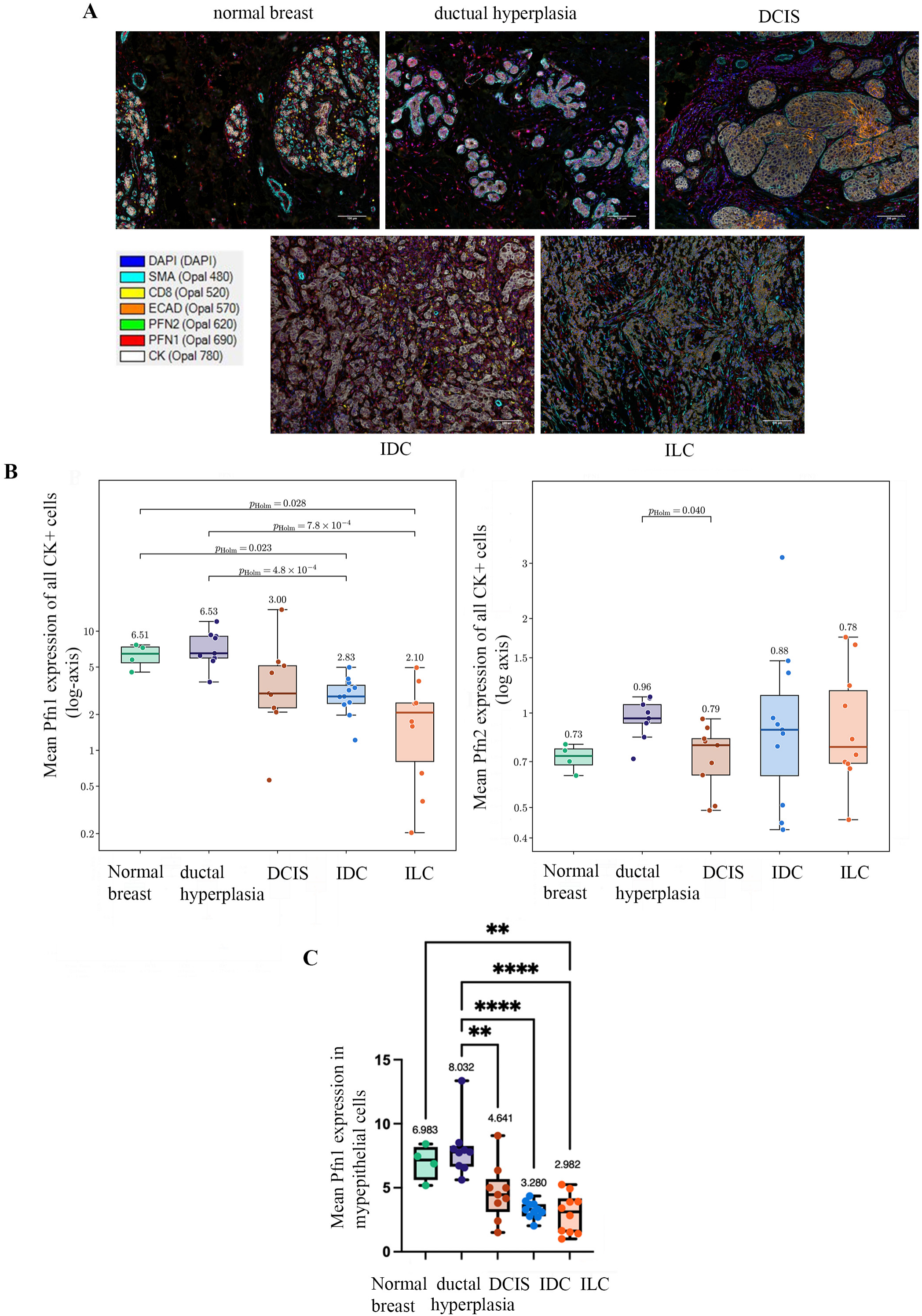
Multiplexed fluorescence immunohistochemistry of human breast cancer TMA. **A)** Fluorescence images of TMA cores representing the indicated tissue types that are stained for Pfn1, Pfn2, E-cadherin, CD8, a-SMA, pan-CK, and DAPI. The TMA represents normal human breast (4 cores), ductal hyperplasia (9 cores), DCIS (7 cores), IDC (11 cores), and ILC (10 cores) tissue samples. Scale bar – 100 μm. **B**) Quantification of mean expression of Pfn1 and Pfn2 in all CK+/aSMA-/CD8- cells on a per-core basis. Pairwise comparisons between groups were performed using two-sided Mann-Whitney U tests on the per-core means, followed by Holm correction for multiple comparisons. Adjusted p-values of less than 0.05 were considered statistically significant. **C)** Quantification of mean expression of Pfn1 in all a-SMA+ cells on a per-core basis (**: p<0.01; ****: p<0.0001).

Next, we performed spatial analyses of Pfn expression in the tumor microenvironment. As part of this analysis, we first compared the expression of the two Pfn isoforms between stroma-occupying epithelial cells with or without neighbors of the same phenotype in DCIS, IDC, and ILC cores. Density distribution plots revealed a distinct leftward shift for Pfn1 (but not for Pfn2) for stroma-occupying tumor cells without neighbors (mark isolated invading tumor cells) in both IDC and ILC when compared to the DCIS. Based on the order of changes in Pfn1 expression (∼1.5 on a log_10_ scale), we estimated that the peak of stroma-occupying tumor cells without neighbors occurred when Pfn1 expression is ∼70% lower than the maxima of DCIS tumor cell expression (**Figure 2A**). The bell-shaped distribution also implies that too low (or total absence) of Pfn1 expression might also be counterproductive for stromal infiltration of tumor cells. When we performed similar analyses for either Pfn2 expression for stroma-occupying tumor cells without neighbors (**Figure 2A**) or any of the two Pfn isoforms for stroma-occupying tumor cells with neighbors (**Figure 2B**), we did not see any IDC- or ILC-specific shift relative to the DCIS tumors. Furthermore, our neighborhood analyses did not reveal any correlation between Pfn (either Pfn1 or Pfn2) expression in tumor cells and CD8 T cell proximity to tumor cells for any of the tumor subtypes (**Figure 2C**). Overall, these clinical correlative findings led us to hypothesize that reduced (but not total lack of) Pfn1 expression promotes an invasive phenotype in DCIS cells in a tumor-intrinsic manner which we set out to explore in experimental models *in vitro* and *in vivo*.

**Figure 2.**
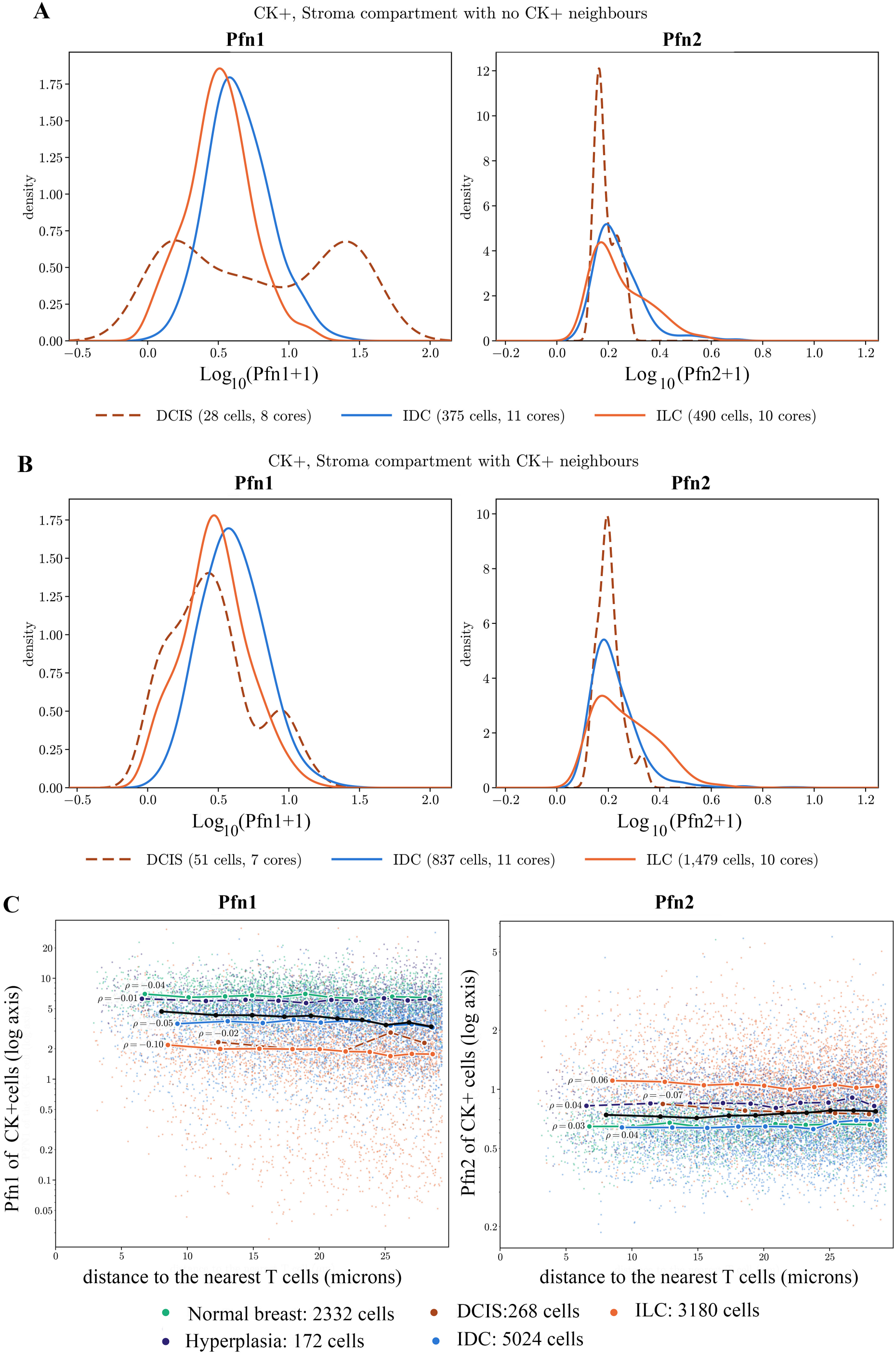
Spatial analyses of Pfn isoforms in breast tumor microenvironment. **A-B)** Expressions of Pfn1 (left) and Pfn2 (right) in all stroma-occupying epithelial cells with (*panel B*) and without (*panel A*) neighbors of the same phenotype in DCIS, IDC, and ILC cores. For each group, the two cell populations were pooled separately across cores, with Pfn1 and Pfn2 intensity values log-transformed and their densities estimated using Gaussian kernels. **C)** Pfn1 (left) and Pfn2 (right) intensities of individual epithelial cells against their distance to the nearest CD8+ T cell within the same core. Points are colored by group, with colored lines representing group-specific trends and black lines representing the overall trend. Spearman’s rank correlation coefficients (ρ) are indicated for each group.

### Pfn1 depletion reduces proliferation but promotes migration and invasion of DCIS cells

To test our hypothesis, we engineered MCF10.DCIS cells (a well-established and widely used human DCIS cell line (Miller et al., 2000)) to express a doxycycline-inducible Pfn1 shRNA (co-expressing an RFP reporter), with scrambled shRNA transfectants serving as a control lineage (co-expressing a GFP reporter) (**Figure 3A**). Immunoblot in **Figure 3B** demonstrates a prominent reduction in Pfn1 expression after 5 days of doxycycline induction. Consistent with Pfn1’s role in actin polymerization and as shown in other cell types including breast cancer cells (Ding et al., 2006; Eder et al., 2026; Kullmann et al., 2011), Pfn1 depletion results in an approximate 30% (+/- 7%) decrease in the average F-actin content per cell (**Figures 3C-D**). Our phenotypic assessment in 2D culture showed the characteristic tight clusters of cell colonies in the control group (consistent with their epithelial lineage from the breast duct lumen), that contrasted with cell spreading and colony scattering in Pfn1 knockdown (KD) DCIS cells (**Figure 3E**). Prompted by this observation, we performed immunoblot analyses of lysates prepared from 2D cultures for canonical EMT-associated markers, namely, E-cadherin, N-cadherin, and vimentin^14,15^. Although the overall expressions of E-cadherin and N-cadherin were not affected, vimentin expression increased dramatically (by ∼3+/-1.14-fold) in DCIS cells upon loss of Pfn1 expression (**Figures 3F-G**), suggesting that Pfn1 depletion promotes a partial EMT-like phenotype in DCIS cells.

**Figure 3.**
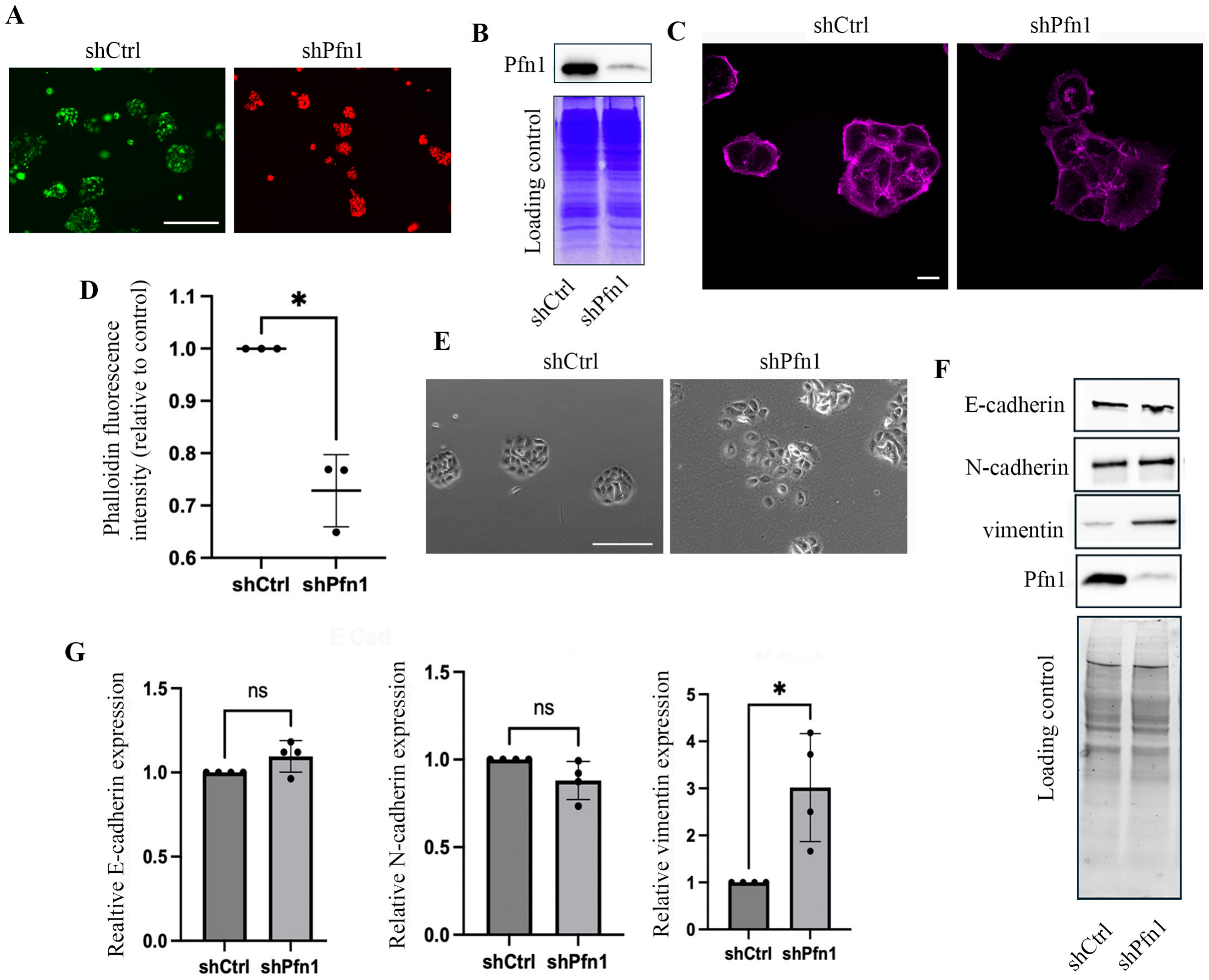
Pfn1-deficient DCIS cells exhibit partial EMT characteristics. **A**) Representative 10x widefield fluorescence images of MCF10A.DCIS cells genetically modified to co-express doxycycline-inducible scrambled shRNA with GFP (shCtrl) or Pfn1 shRNA with mCherry (shPfn1); scale bar – 200 μm. **B)** Representative Pfn1 immunoblot of total extracts derived from control vs Pfn1 KD cells (Coomassie-stained gel serves as the loading control). **C-D)** Representative 60x confocal images of phalloidin-stained cells (panel C) and quantification of the relative F-actin content of ∼ 300 cells per trial (total 877 cells per group) (*panel D*) in control vs Pfn1 KD groups; scale bar – 20 μm. Data is summarized from quantification of 3 independent experiments where the average phalloidin fluorescence of Pfn1 KD cells was normalized to that of control cells for each experiment. **E)** Representative 20x widefield phase contrast images of control and Pfn1 KD cells; scale bar – 100 μm. **F-G)** Representative immunoblots (*panel F*) along with associated quantification (panel G) showing the relative changes in the expressions of the indicated protein of interest in response to acute Pfn1 depletion (total protein gel in panel F serves as the loading control); bar graphs in panel G were summarized from 4 independent experiments. Student’s t-test was performed for statistical comparison of means in panels D and G (*: p<0.05).

Proliferation assays performed in 2D culture settings revealed a significantly slower rate of proliferation of Pfn1 KD cells vs their control counterparts with an estimated 50% shorter doubling time of control cells (26.9 +/-5.6 hrs) vs Pfn1-KD cells (40.1+/-7.4 hrs) (**Figures 4A-B**). This was further corroborated in 3D Matrigel-on-top (MoT) outgrowth assays where single-cell outgrowth of MCF10A.DCIS cells over a 14-day culture period was also prominently inhibited, underscored by 14.1 +/- 4.7- and 5.2 +/- 2.3-folds increase in the area coverage of cells from the day of seeding in control and Pfn1 KD groups (equivalent to an overall ∼63.5% reduction in 3D outgrowth of Pfn1-deficient cells) (**Figures 4C-D**). These results support Pfn1’s requirement for proliferation of DCIS cells in both 2D and 3D culture environments.

**Figure 4.**
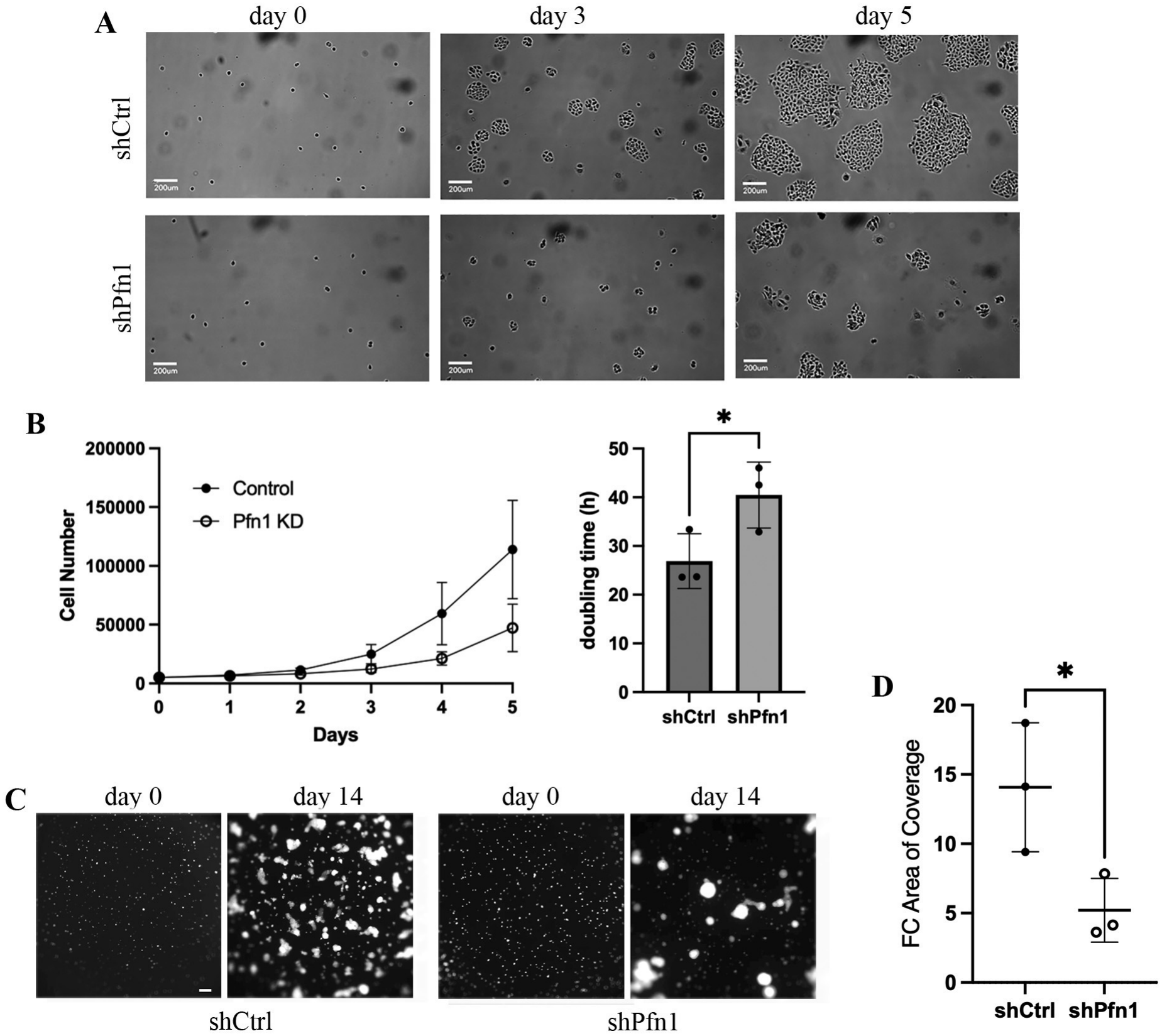
Pfn1 depletion reduces proliferation of DCIS cells in both 2D and 3D cultures. **A-B)** Representative 10x widefield phase contrast images (*panel A*) of control and Pfn1 KD MCF10.DCIS cells on the indicated days following seeding at single-cell density (on day 0) in a 2D culture setting. Panel B shows the cell proliferation kinetics along with the doubling time (calculated by log-linear regression of cell number over the course of 5 days of culture for each trial) comparing the two groups (n = 3 experiments). **C-D**) Representative 4x widefield fluorescent images (*panel C*) of control and Pfn1 KD MCF10.DCIS cells on the day of and 14 days after cell seeding in the 3D MoT assay. Panel D represents the fold-increase in cell coverage area over the course of 14-day culture for the two groups (n=3 experiments). A t-test was performed for statistical comparison of means in panels B and D (*: p < 0.05).

Next, we performed wound-healing assays to assess the impact of Pfn1 loss on 2D migration of DCIS cells. These experiments were conducted either in mono-culture settings of control vs Pfn1 KD cells, or in a co-culture setting established by seeding these two groups of cells at a 1:1 ratio. We included the co-culture group in these experiments to model the heterogeneous Pfn1 expression observed in patient tumors and to assess whether the presence of Pfn1-proficient cells could potentially influence the behavior of Pfn1-deficient cells (or vice versa) through a crosstalk mechanism. As judged by the overall measurements of wound closure area, the bulk migration of Pfn1 KD cells was significantly enhanced vs control cells in monoculture settings. However, the average wound closure speed observed in the co-culture setting was almost identical to that measured for control cells alone (**Figures 5A-B**). Since our control and Pfn1 KD cells express different fluorescent reporters, we complemented these analyses by single-cell tracking of migration of individual control and Pfn1 KD cells at the wound edge in both monoculture and co-culture settings. These analyses showed that in mono-culture settings, the values of both average total and average net migration distance were approximately twice as high for Pfn1 KD cells as for their control counterparts. While there was no significant change in either net or total distance for control cells between mono- and co-culture settings, both net and total distance for Pfn1 KD cells were drastically reduced in the co-culture setting, suggesting that the presence of Pfn1-proficient cells somehow exerts an inhibitory influence on the migratory behavior of Pfn1-deficient cells (**Figures 5C-D**). To further validate these observations in 3D culture settings, we performed tumor spheroid invasion assays in a collagen matrix where tumor spheroids were pre-formed from either control cells alone or Pfn1-KD cells alone or different ratios (3:1, 1:1, and 1:3) of control to Pfn1 KD cells. Consistent with our 2D migration data, tumor spheroids containing exclusively Pfn1 KD cells exhibited the highest area of invasion compared to all other groups (14.63+/-3.12-fold increase from d0). This was 1.52x higher than that of spheroids containing only control cells (9.62+/-2.38-fold increase from d0), a difference we found to be statistically significant (**Figures 5E-F**). In the co-culture setting, we also observed a general trend in the invasion area when Pfn1 KD cells were in excess relative to control cells. These data support a model where DCIS tumors with a higher population of cells with low Pfn1 expression may be more prone to an invasive phenotype.

**Figure 5.**
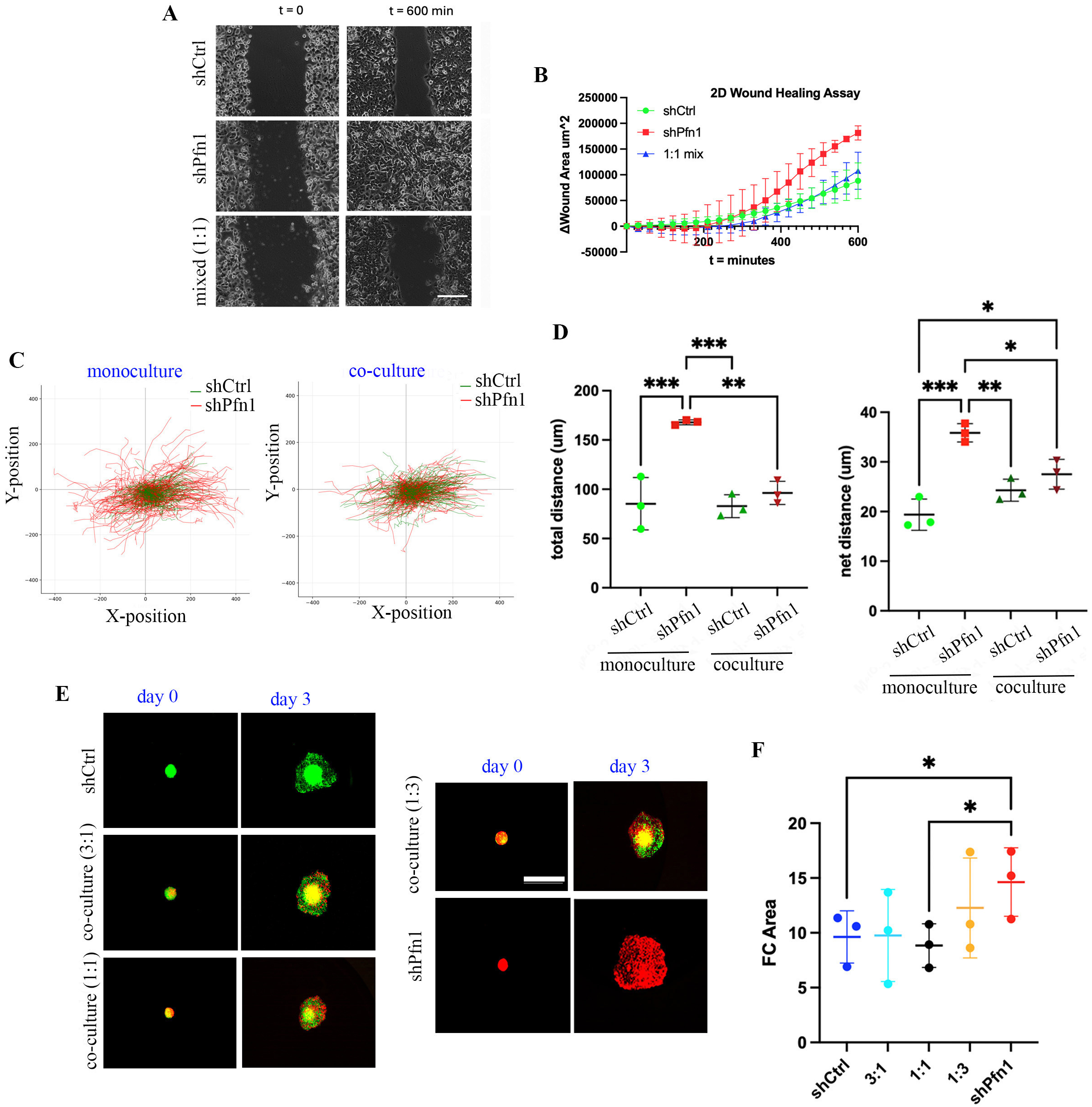
Pfn1 depletion promotes migration and invasion of DCIS cells. **A-D**) Representative 10x widefield phase contrast images (*panel A;* scale bar – 200 μm) of wound healing migration assays of control and Pfn1 KD MCF10.DCIS cells in either monoculture or a 1:1 co-culture setting. Panel B depicts the graphical representation of the change in wound area as a function of time (data are based on the average of 3 independent trials). Panels C and D show the Rose plots depicting the XY trajectory of individual cells at the wound edge and quantification of distance (net and total) traveled by each group of cells in mono-vs co-culture settings. **E-F**) Representative 2.5x widefield fluorescent images of tumor spheroids formed by different ratios of control (green) and Pfn1 KD (red) cells on days 0 and 3 after seeding within a 3D collagen matrix showing invasion of tumor spheroids (*panel E*; scale bar – 1000 μm). Panel F shows the relative invasion of tumor spheroids for each of the five groups (n=3 experiments). Data were analyzed with One-Way ANOVA with repeated measures followed by a Tukey Post Hoc test (*: p<0.05; **:p<0.01).

### Pfn1-deficient DCIS tumors show hallmarks of invasive progression and EMT in vivo

Since EMT-like morphological transition is a key driver of DCIS-to-IDC progression, we next performed *in vivo* studies, where we orthotopically implanted either control or Pfn1 KD DCIS cells into the fourth inguinal mammary fat pads of 5-week-old female immunocompromised mice. Pfn1 KD was triggered by doxycycline 7 days before *in vivo* implantation, and the mice were maintained on doxycycline-containing water throughout the observation period. Consistent with the slower rate of proliferation of Pfn1 KD cells in both 2D and 3D cultures, the average end-point tumor burden of Pfn1 KD tumors (0.409 +/- 0.098g; n = 7 mice) was significantly lower than that of control tumors (0.654 +/- 0.158g; n = 6 mice), and this difference was found to be statistically significant (**Figure 6A**). Based on the hematoxylin and eosin (H&E) staining of tumor histosections, the most striking difference between the two groups was the stromal dispersion of Pfn1 KD cells throughout the tumor, contrasting the typical confined nature (i.e., bound by an ECM barrier) of the control DCIS tumors, suggesting invasive progression of DCIS tumors induced by loss of Pfn1 (**Figure 6B**). Since key hallmarks of invasive progression of DCIS are loss of total/membrane E-cadherin expression in tumor cells and basement membrane disruption, we performed immunofluorescence (IF) staining of tumor histosections for Pfn1, type IV Collagen (Coll-IV; a major component of the basement membrane), and E-cadherin. IF staining for Pfn1 confirmed maintenance of Pfn1 silencing *in vivo* (**Figure 6B**). Examination of Coll IV staining revealed dense collagen networks surrounding control DCIS tumors, a feature that was visibly undetectable in Pfn1 KD tumors. Both Coll IV-positivity of tumor area and the fluorescence intensity of Coll IV-positive areas were prominently lower in Pfn1 KD vs control tumors (**Figures 6B, D).** Although our immunoblot analyses did not reveal any change in the total E-cadherin expression between control and Pfn1 KD cells in 2D culture, Pfn1 KD tumors exhibited a drastic reduction in E-cadherin expression (along with loss of E-cadherin localization at the plasma membrane, assessed qualitatively) vs their control counterparts (**Figures 6C, D**). These data demonstrate that Pfn1 loss promotes EMT-like features in DCIS tumors *in vivo*.

**Figure 6.**
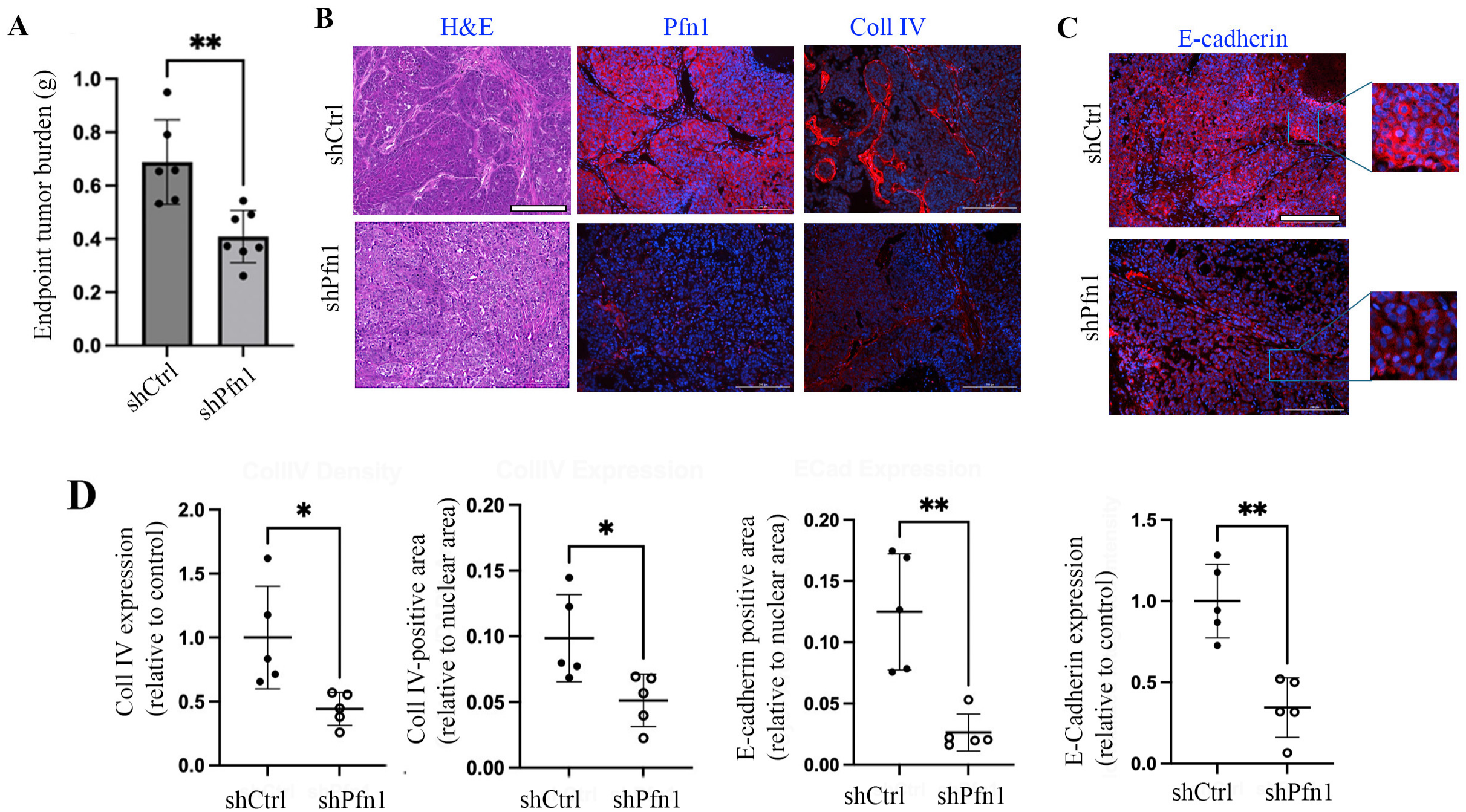
Pfn1 depletion promotes an invasive phenotype of DCIS cells in vivo. **A)** Quantification of end-point tumor burden in mice inoculated with control vs Pfn1 KD DCIS cells. Analysis represents n = 6 (control) and n = 7 (Pfn1 KD) mice pooled from 2 experiments. **B-D)** Representative 10x H&E (*panel B*) and immunofluorescence (Pfn1 and Coll IV – *panel B*; E-cadherin – *panel C*) staining images of tumor histosections (scale bar – 200 μm). The magnified panels of insets in panel C show reduced total/membrane staining of E-cadherin in Pfn1 KD tumors. Panel D shows the quantifications comparing the area-positivity (relative to DAPI+ area) and expression (quantified by integrated fluorescence intensity, normalized to that of the control) of Coll IV and E-cadherin between control and Pfn1 KD tumors, with each data point representing an individual tumor (5 tumors per group analyzed). A Student’s t-test was performed for statistical comparison of means for panel D. (*: p<0.05; **: p<0.01).

### Pfn1 depletion promotes an EMT-associated gene expression program through activating the P38-MAPK pathway

To further determine whether an EMT-like genetic program is enacted in DCIS cells, we performed RNA sequencing (RNAseq) of control and Pfn1 KD cells, which revealed differential expression (absolute log_2_FC >= 0.585, p_adj_ <= 0.05) of a total of 1018 genes (740 upregulated, 278 downregulated) induced by loss of Pfn1 (**Figure 7A**). Notably, the expression of transforming growth factor beta 1 (TGFβ1), a key inducer of EMT, was prominently upregulated in Pfn1 KD cells (p_adj_ = 5.4×10⁻¹⁹, log_2_FC = 2.156) (**Figure 7A**). In line with this discovery, we found evidence for hallmark genetic signatures of EMT and TGFB pathway activation, with 55 of the 249 genes in the gene set being upregulated (only 3 downregulated), including upregulation in the expression of common EMT-associated markers e.g. fibronectin 1 (FN1), various integrin subunits (ITGα5, ITGα2, ITGβ3, ITGβ1), matrix metalloprotease 2 (MMP2), decapentaplegic homolog 3 (SMAD3), and vimentin (VIM) (**Figure 7B**). These transcriptomic changes were further validated by quantitative RT-PCR analyses (**Figure 7C**). As per Upstream Regulatory Analysis (URA) of the transcriptomic data, EMT-related transcription factors (SNAIL1 and ZEB1), several mechanosensitive transcription factors (MRTFA, MRTFB, and YAP) and SMAD-family transcription factors (SMAD3 and SMAD4) were predicted to be activated in response to loss of Pfn1 expression in DCIS cells (**Figure 7D**). Given TGFβ’s central role in EMT program, we next asked whether blocking TGFβ signaling could abrogate the upregulation of EMT-associated genes induced by loss of Pfn1. For these studies, we treated control and Pfn1 KD cells with 10 μM of either SB-431542 (abbreviated as SB-431 hereon), a small-molecule ATP-competitive inhibitor of ALK4(TGFβR1), ALK5, and ALK6 that prevents SMAD2/3 phosphorylation and consequent suppression of signaling induced by TGFβ-superfamily ligands, or equivalent vehicle control. We a priori confirmed that 10 μM SB431 treatment is sufficient to completely block SMAD2/3 phosphorylation (*data not shown*). SB431 treatment reduced the expressions of TGFβ1, vimentin, FN1, and MMP2 in both control and Pfn1 KD cells, and notably, blocked transcriptional elevation of FN1 and vimentin induced by loss of Pfn1 (**Figure 7E**), suggesting the importance of TGFβ signaling in invoking EMT-like genetic program triggered by Pfn1 depletion. Somewhat unexpectedly, we did not see any evidence for an increase in SMAD2/3 phosphorylation in Pfn1 KD cells, either in the basal state or in response to TGFβ stimulation (**Figure 7F**). This led us to speculate that Pfn1 depletion might potentiate transcriptional outputs of TGFβ signaling by other EMT-inducing gene regulation programs rather than by stimulating TGFβ receptor activation per se.

**Figure 7.**
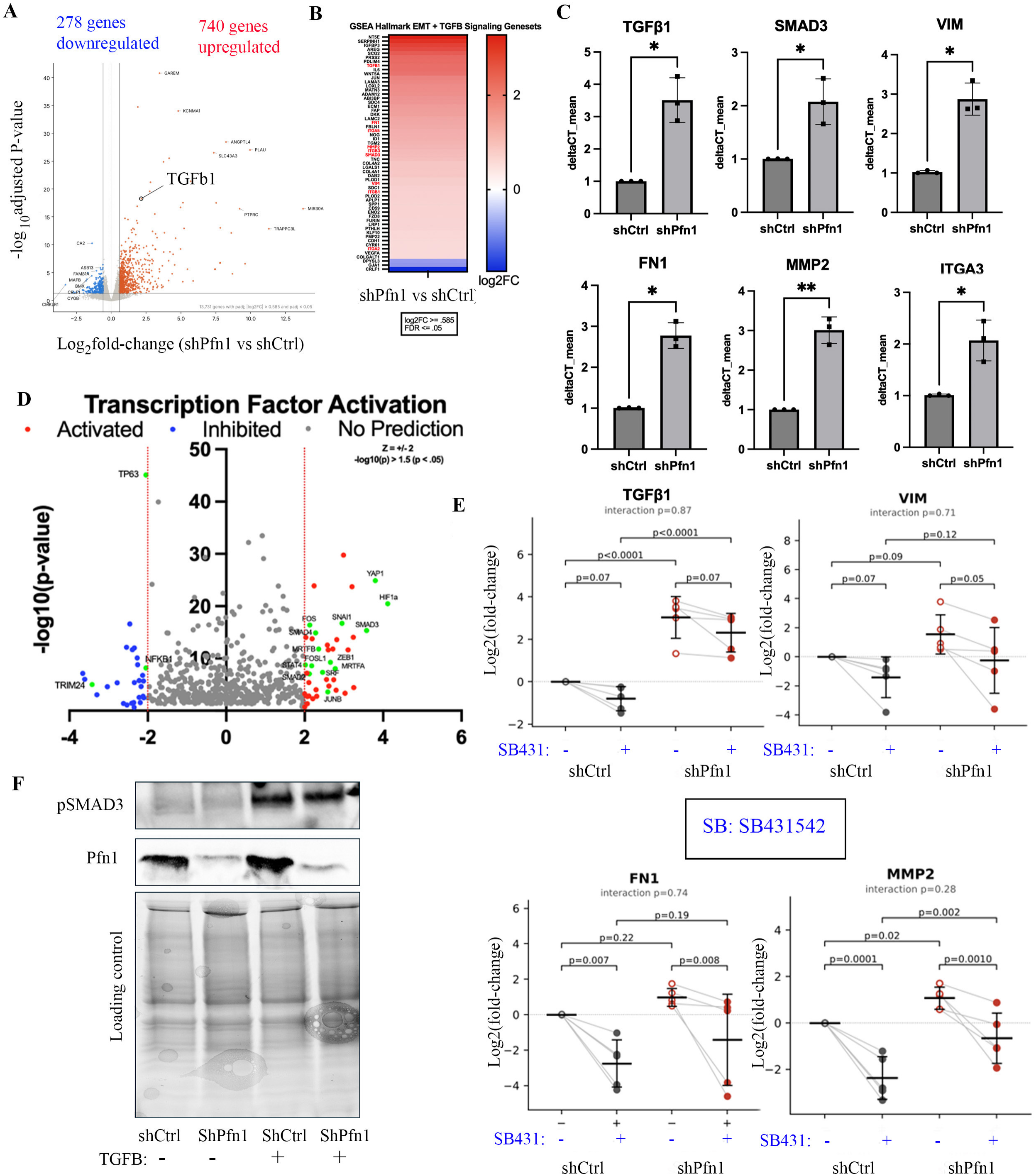
Transcriptomic changes induced by Pfn1 depletion in DCIS cells. **A)** Volcano plot representing differentially expressed genes (DEGs, absolute log_2_FC >= 0.585, p-adj <= 0.05) between Pfn1 KD and control DCIS cells (n = 3 biological replicates per group). **B)** Heat plot showing transcriptional upregulation of GSEA Hallmark EMT and TGFb signaling gene sets in Pfn1 KD cells. **C)** Relative mRNA expression of select EMT-associated genes (TGFβ1, SMAD3, VIM, FN1, MMP2, ITGa5) in control vs Pfn1 KD DCIS cells as determined by qRT-PCR (n = 3 trials per quantification). **D)** Volcano plot representing Upstream Regulatory Analysis (URA)-predicted transcription factors that are either activated or repressed upon Pfn1 depletion (cut-off criteria: |activation Z-score| >= 2, p-adj <= 0.05). **E)** Relative mRNA expression of the indicated genes in control and Pfn1 KD cells with or without (vehicle control) the treatment of SB431542. **F)** Representative immunoblots for phospho-SMAD3 (pSMAD3) and Pfn1 of total extracts prepared from control and Pfn1 KD DCIS cells following treatment with recombinant TGFb (or vehicle control) for 30 minutes. Data were analyzed by Student’s t-test in panel C, and by two-way repeated-measures ANOVA, followed by Holm-Sidak simple effect tests in panel E (*: p<0.05; **: p<0.01).

MRTF (myocardin-related transcription factor) / SRF (serum-response factor) complex is an actin-regulated transcriptional machinery that amplifies TGFβ-driven EMT gene expression programs and promotes EMT (Morita et al., 2007). Our transcriptomic analyses predicted activation of both MRTF isoforms (MRTFA and MRTFB) and SRF (**Figure 7E**) and showed prominent elevation of several canonical CArG-box-regulated gene signatures (based on the genome-wide computational and empirical definitions of SRF/MRTF target genes established in prior literature (Miano et al., 2007; Sun et al., 2006)) of the MRTF/SRF transcriptional complex (**Figure 8A**). Although actin polymerization is typically linked to the activation of the MRTF/SRF transcriptional complex (Miralles et al., 2003; Vartiainen et al., 2007) (a feature that is inconsistent with reduced actin polymerization in the setting of silencing of Pfn1), it has been shown in the literature that P38-MAPK (a stress-activated protein kinase) can promote MRTF/SRF activity albeit in a cell-type-dependent manner (Ding et al., 2022; Miranda et al., 2017; Wang et al., 2022). Interestingly, as per URA, we identified P38-MAPK as one of the top candidate protein families that is predicted to be activated in Pfn1-deficient DCIS cells (**Figure 8B**), which we further validated by phospho-immunoblot analyses (**Figures 8C-D**). As shown in other previous studies (Németh et al., 2004; Oren et al., 1999), we confirmed that p38MAPK activation in DCIS cells is also dramatically stimulated in response to acute treatment of LatB (an actin depolymerizing drug) (**Figures 8E-F**), suggesting that Pfn1 depletion may somehow trigger p38MAPK activation at least partly through F-actin control. To further determine whether P38-MAPK activation is linked to Pfn1-dependent changes in EMT-associated gene expression, we probed for the expressions of vimentin, FN1, and MMP2 in control and Pfn1 KD DCIS cells with or without pre-treatment of SB203580, an ATP-competitive P38-MAPK inhibitor (denoted as P38MAPKi hereon). Encouragingly, pharmacological inhibition of P38MAPK completely blocked transcriptional elevation of all three genes induced by Pfn1 depletion (**Figure 8G**). Our RNAseq analyses showed that P38-MAPK inhibition had a much stronger impact on the transcriptional program in Pfn1 KD (more than 2000 DEGs) than control (a total of 82 DEGs) cells (**Figure 9A**). Notably, Pfn1-depletion induced transcriptional elevation of many EMT-associated and MRTF/SRF-target genes were reversed upon P38MAPK inhibition (**Figures 9B-C**). Consistent with elevated expression of MRTF/SRF-target genes, nuclear MRTF-A content was found to be increased in Pfn1 KD cells (**Figures 9D-E**). Furthermore, treatment with CCG-1423 (a small molecule that diminishes MRTF/SRF signaling) led to prominent decrease in the expression of all three EMT-related genes (vimentin, MMP2, and FN1) in Pfn1 KD cells. At least, CCG-1423 treatment directionally reversed the trend of FN differential and abrogated the vimentin differential between control and Pfn1 KD cells while MMP2 differential was still maintained (**Figure 9F**). Collectively, these findings support a scenario that P38-MAPK hyperactivation plays a key role in enacting EMT-associated genetic program in Pfn1-deficient DCIS cells, at least partly in an MRTF-dependent manner (**Figure 9G**).

**Figure 8.**
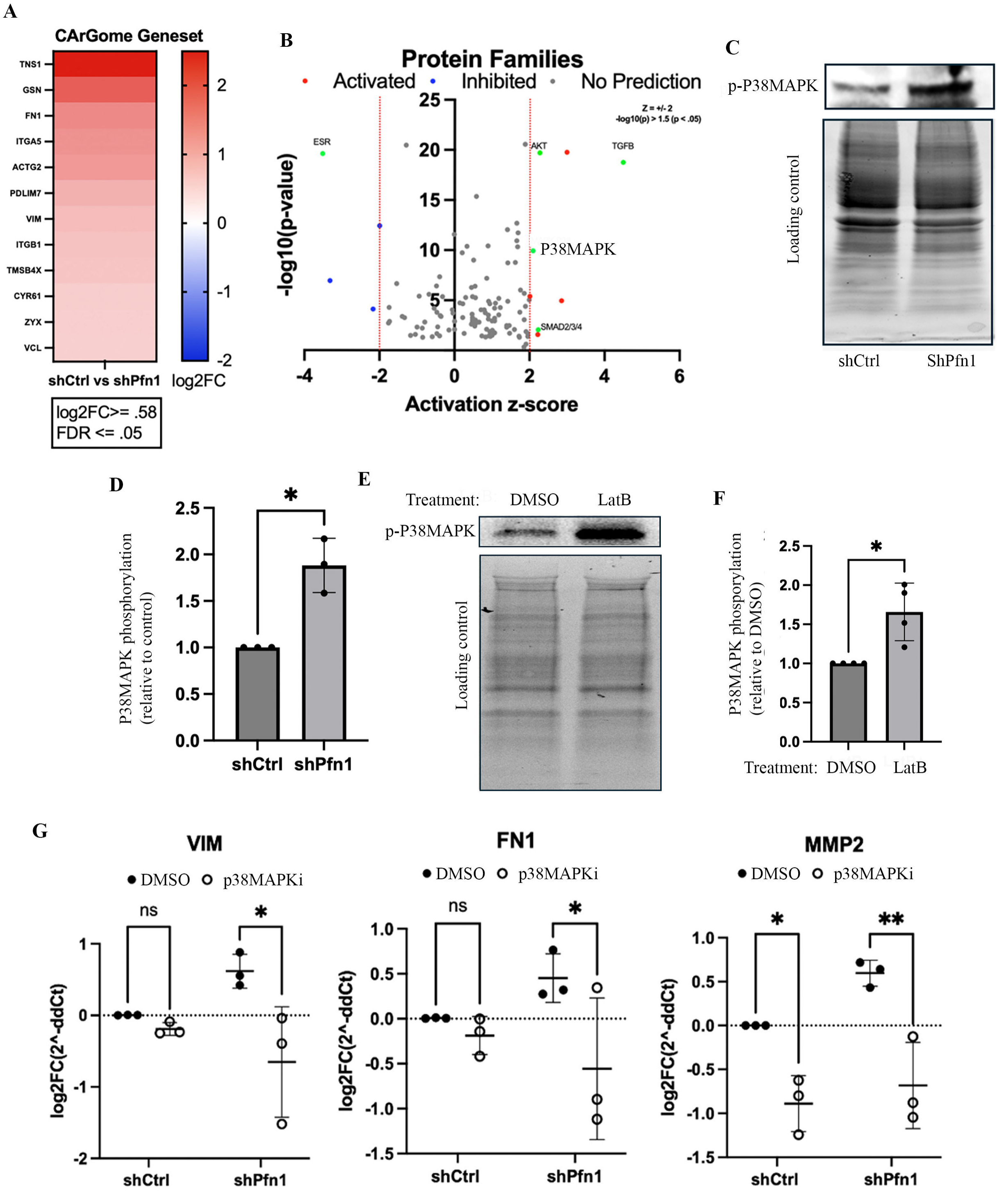
Pfn1 depletion promotes transcription of EMT-associated genes via upregulating P38MAPK activation. **A)** Heat plot showing transcriptional upregulation of MRTF/SRF target genes (from a curated CArGome gene set) in DCIS cells upon Pfn1 depletion based on RNAseq analyses. **B)** Volcano plot representing URA-predicted protein families that are either activated or repressed upon Pfn1 depletion (cut-off criteria: |activation Z-score| >= 2, p-adj <= 0.05). **C-D)** Representative immunoblot (panel C) and quantification (panel D) of phospho-P38MAPK (pP38MAPK) in control vs Pfn1 KD DCIS cells. **E-F)** Representative immunoblot (panel E) and quantification (panel F) of pP38MAPK in DCIS cells following 30 min treatment with LatB (or vehicle control). **G)** Relative mRNA expression of the indicated genes in control and Pfn1 KD cells with or without (vehicle control) the treatment with the MAPK p38 inhibitor SB203580 (denoted as P38MAPKi). Data were analyzed by Student’s t-test in panel F and two-way repeated-measures ANOVA, followed by Holm-Sidak simple effect tests in panel G. (*: p<0.05; **: p<0.01).

**Figure 9.**
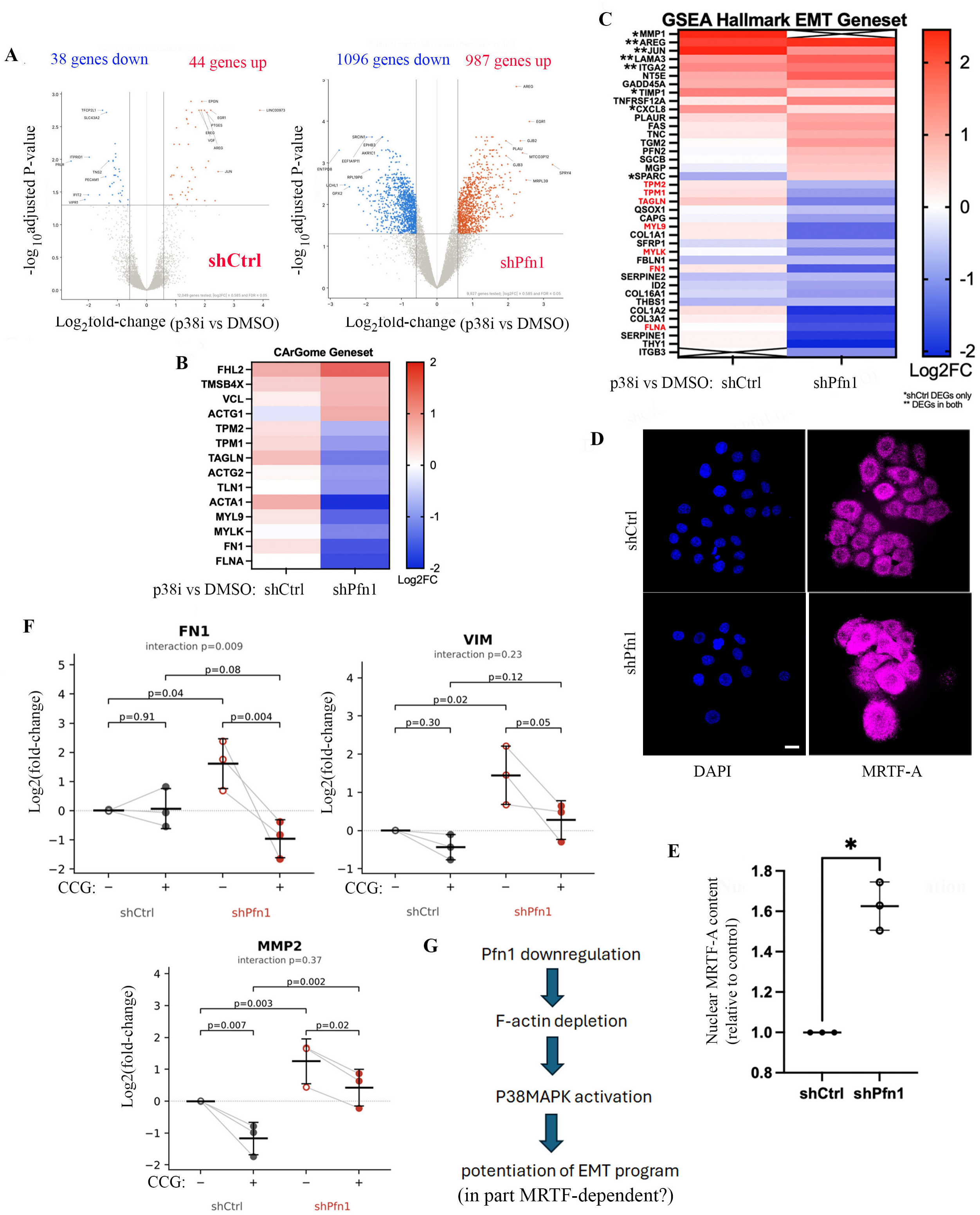
Functional implication of p38MAPK/MRTF signaling in promoting EMT-associated gene signatures in Pfn1-depleted DCIS cells. **A)** Volcano plots representing DEGs (cut-off criteria: absolute log_2_FC >= 0.585, p-adj <= 0.05) in control and Pfn1 KD DCIS cells with or without treatment with P38MAPKi (n=3 biological replicates/treatment condition). **B-C)** Heat plots showing P38MAPKi-induced reversal of expression of many GSEA hallmark EMT (*panel B*) and CArGome (*panel C*) gene sets in Pfn1 KD cells. **D-E)** Representative 3D-stacked rendition (volume-integrated) of confocal images (*panel E*) of control and Pfn1 KD DCIS cells immunostained for MRTF-A (with DAPI counterstaining). Panel F summarizes the nuclear MRTF-A quantification between the two groups (n=3 experiments; a total of 364 control and 422 Pfn1 KD cells were analyzed). **F)** Relative mRNA expression of the indicated genes in control and Pfn1 KD cells with or without (vehicle control) the treatment of CCG-1423 (denoted as CCG). **G)** Proposed mechanism of how Pfn1 depletion could potentially stimulate the EMT program via promoting P38MAPK signaling. Data were analyzed by Student’s t-test in panel E and two-way repeated-measures ANOVA, followed by Holm-Sidak simple effect tests in panel F (*: p<0.05; **: p<0.01).

## DISCUSSION

Despite the well-established pro-migratory role of Pfn1 in physiological contexts, Pfn1 expression is reduced (but is rarely completely lost) in human breast cancer relative to normal mammary epithelial counterpart. While previous studies revealed acquisition of hypermigratory phenotype of IDC cells upon Pfn1 depletion(Bae et al., 2010; Bae et al., 2009), at what stage of the disease progression Pfn1 expression is altered and the potential impact of Pfn1 loss on the early non-invasive stage of the disease remained unclear. In this study, we report several new findings. First, our TMA studies reveal that Pfn1 expression is reduced as early as the DCIS stage of the disease. Second, by leveraging spatial analyses of breast tumor microenvironment, we were able to construct for the first time population distribution of stroma-occupying tumor cells with or without neighbors as a function of Pfn expression. Those analyses implied that tumor cells with low range (but not total absence) of Pfn1 expression are better primed for stromal infiltration as individual cells. Third, consistent with these human cancer-related findings, we demonstrated for the first time invasive progression of DCIS tumors induced by Pfn1 depletion that correlated with prominent alterations in basement membrane matrix (loss of coll-IV) and EMT-like features (marked by repression of E-cadherin expression) observed in Pfn1-depleted tumors. Fourth, our *in vitro* studies showed that Pfn1 loss can trigger an EMT-inducing genetic program in DCIS cells via activating P38MAPK signaling. Collectively these findings suggest that Pfn1 downregulation may play a role in EMT induction and DCIS-to-IDC progression in breast cancer.

Our findings that Pfn1 depletion reduces proliferation but confers enhanced migratory and invasive capability to DCIS cells further underscores context-specific role of Pfn1 in cell migration as we and others previously established in carcinoma cell lines (Ding et al., 2014; Shen et al., 2016; Wu et al., 2006). Our previous studies linked membrane phosphoinositide alteration and phosphophoinositide-dependent membrane recruitment of select pro-migratory protein complexes (specifically lamellipodin/Ena-VASP complex) to the hypermigratory phenotype of Pfn1-deficient breast cancer cells (Bae et al., 2010; Bae et al., 2009). However, since those mechanistic studies were performed in a post-EMT breast cancer cell line lacking E-cadherin expression, whether the same mechanism operates in DCIS cells is unclear. Given the epithelial characteristics of DCIS cells, we speculate that induction of an EMT-like transcriptional program at least partly contributes to the hypermigratory behavior of Pfn1-deficient DCIS cells – however, a rigorous testing of this would require additional studies examining the impact of genetic interference of master transcriptional regulators of EMT (e.g. twist, snail) on Pfn1-dependent changes in DCIS cell migration.

Our co-culture-based migration studies suggest potential crosstalk between Pfn1-proficient and -deficient DCIS cells. Specifically, our experimental findings demonstrate that presence of Pfn1-proficient cells slows down the migration of Pfn1-deficient cells in both 2D and 3D culture environments. We consider at least two possible explanations underlying this observation. First. it is possible that certain secreted factors from Pfn1-proficient cells have inhibitory effects on the migration of Pfn1-deficient cells, a scenario that can empirically tested in the future by comparative secretome profiling of Pfn1-proficient and -deficient cells and indirect coculture-based migration studies. Second, there might also be a contact-dependent mechanism by which Pfn1-proficient cells exert a brake on the migration of Pfn1-deficient cells. Previous work from our group showed that Pfn1 overexpression upregulates R-cadherin expression in MDA-MB-231 breast cancer cells and restores adherens junctions in this mesenchymal breast cancer cell line in an R-cadherin-dependent manner (Zou et al., 2009). R-cadherin is expressed in normal mammary epithelium and DCIS but is reduced in IDC, and loss of R-cadherin promotes mammary tumor progression (Agiostratidou et al., 2009). Therefore, it is possible that Pfn1 loss reduces the expression and/or junctional localization of R-cadherin in DCIS cells, and homo- or heterophilic interaction of cadherins between Pfn1-proficient and -deficient cells may somehow constrain the migration of Pfn1-deficient cells.

An important difference between our in vitro and in vivo findings was that E-cadherin expression was unaffected in DCIS cells by Pfn1 depletion in 2D culture but was markedly reduced in Pfn1-deficient tumors. The tumor microenvironment is far more complex, and signals from stromal cells such as adipocytes, fibroblasts, and myoepithelial cells, as well as matrix properties, can influence the phenotype of cancer cells. It is therefore possible that Pfn1 depletion sensitizes DCIS cells to these cues, revealing phenotypes not apparent in the culture conditions.

We herein show that Pfn1 depletion leads to transcriptional upregulation of TGFβ1 in DCIS cells (consistent with URA-predicted activation of TGFβ pathway in Pfn1-deficient cells) and our TGFβ receptor blockade studies further suggest critical importance of TGFβ pathway in upregulating several key EMT-associated genes in response to Pfn1 depletion. However, since we did not see any evidence for SMAD2/3 phosphorylation (occurs directly downstream of TGFβ receptor activation) in Pfn1 KD cells, we speculate that Pfn1 loss potentiates transcriptional outputs of TGFβ signaling rather than by stimulating TGFβ receptor activation per se. This may also explain why TGFβ receptor blockade failed to normalize the TGFβ1 transcript differential between control and Pfn1 KD cells even though TGFβ1 is known to promote its own expression through autocrine signaling (Kim et al., 1990; Van Obberghen-Schilling et al., 1988). Given our evidence for P38MAPK activation and URA-predicted activation of the components (Jun, Fos) of the AP1 complex (a transcriptional complex that is activated by MAPK including P38MAPK, binds to the TGFβ1 promoter, and facilitate its transcription (Kim et al., 1990)) in Pfn1 KD cells, the P38MAPK-AP1 axis may be one potential mechanism of transcriptional upregulation of TGFβ1 in Pfn1-deficient cells. Since MRTF/SRF signaling has been also linked to TGFβ1 upregulation and induction of EMT in various contexts including cancer and conversely, TGFβ signaling promotes MRTF/SRF signaling (Charbonney et al., 2011; Liu et al., 2020; Morita et al., 2007; Yang et al., 2012), Pfn1 depletion may also augment the feed-forward loop of MRTF-TGβ1 signaling in a P38MAPK-dependent manner. Our observation that Pfn1 loss enhances the expression of MRTF/SRF target genes in DCIS cells is highly counter-intuitive given that actin monomer sequesters MRTF in the cytoplasm and therefore actin depolymerization is conventionally associated with attenuation of MRTF/SRF activity. While our transcriptomic studies point to a role of P38MAPK signaling in alteration of MRTF/SRF-target genes in Pfn1 KD cells, the underlying mechanism remains unclear at present.

We acknowledge several limitations of the present study. First, our in vitro and in vivo studies used a single DCIS cell line, MCF10DCIS.com, which is xenograft-derived and lacks ER, PR, and HER2(Miller et al., 2000). Unfortunately, however, very few DCIS-derived lines exist, with the other widely used model being SUM225CWN, which is derived from a chest wall recurrence of DCIS and overexpresses HER2 (Forozan et al., 1999). Neither SUM225CWN nor MCF10DCIS.com represents ER-positive luminal DCIS, which accounts for about 70-80% of the human disease, while HER2-amplified and triple-negative disease represents roughly 25% and 5% of DCIS, respectively (Schandiz et al., 2023). Therefore, our future studies need to be extended to patient-derived DCIS tumors that retain luminal characteristics for generality of our findings. A second limitation is adoption of mammary fat-pad injection of DCIS cells in our mouse model studies. Although this is a widely used in vivo procedure and captures stromal dispersion and features of invasive progression, it does not recapitulate intraductal to invasive growth. The MIND (Mouse INtraDuctal) model, in which cells are injected intraductally, preserves ductal confinement and the associated microenvironment (Hong et al., 2022), and therefore, patient-derived MIND models may better represent the clinical scenario. Lastly, our patient tissue analysis consisted of a small sample size, with a relatively small number of cores per tissue type. Validation with larger cohorts with outcome data is needed to determine whether Pfn1 expression status predicts DCIS-to-IDC progression.

## MATERIALS AND METHODS

### Cell Culture and Cell Line Generation

MCF10.DCIS cells (a generous gift from Dr. Bonnie Sloane, Wayne State University) were cultured in complete medium composed of 1:1 Dulbecco’s Modified Eagle Medium/Ham’s Nutrient Mixture F-12 with GlutaMAX (Thermofisher #10565018), supplemented with 10% heat-inactivated fetal bovine serum (Thermo Fisher Scientific 10438-034) and 100 μg/ml streptomycin (Thermo Fisher Scientific #15140122). Doxycycline (Dox)-inducible TRIPZ Pfn1 Lentiviral shRNA vector (antisense targeting sequence: CACGTAAAAACTTGACCGG; this vector also contains a turbo-RFP reporter) was purchased from Dharmacon. Cells were transduced with Pfn1 shRNA-encoding lentivirus (MOI – 5) or control shRNA lentivirus (encodes a GFP reporter). Stable clones were selected and maintained with 2.5 µg/mL puromycin (Medchem Express, HY-B1743) and 1mg/mL G418-Sulfate (Gibco, 10131035). Doxycycline Hyclate (Thermofisher J60579.22) was prepared at 1mg/mL and administered to these cells at a final concentration of 1ug/mL to trigger Pfn1 KD, and experimental analyses were performed 4-7 days after initial doxycycline induction, with media replenished every other day. All cell lines were routinely screened for confirmation of mycoplasma-free status by PCR.

### Pharmacological studies

In experiments involving SB431542 (Medchem Express HY-10431), the compound was obtained as 1 mL of a 10mM solution in DMSO, stored at −20 °C, and added to cells at a final concentration of 10μM overnight before experimental analysis. P38MAPK-inhibitor Adezmapimod (SB203580, Medchem Express HY-10256) was obtained as 1mL of a 10mM solution in DMSO, stored at −80 °C, and added to cells at a final concentration of 10μM overnight before experimental analysis. CCG-1423 (Medchem Express HY-13991) treatment was performed at a final concentration of 10 μM overnight before experimental analysis. To induce actin depolymerization, cells were treated with 1 μM Latrunculin B (Sigma-Aldrich, L5288) for 30 minutes before experimental analysis. Recombinant human TGFβ1 (Thermofisher 100-21-10UG) treatment was performed at a concentration of 10ng/mL for 30 minutes before experimental analysis.

### Proliferation assays

For two-dimensional proliferation assays, cells were seeded at a density of 5,000 cells per well in 6-well plates, with each condition performed in triplicate, and cultured in complete growth medium for 5 days. We monitored cell proliferation using a Millicell Digital Cell Imager (Millipore Sigma, MDCI10000). At least 10 images were acquired per well at each time point, and the imaging software estimated the total number of cells per well based on the known surface area of a 6-well plate well. The mean cell number per well was calculated across the three technical replicate wells for each condition and plotted as a function of time to generate a proliferation curve. Log-linear regression was used to calculate the doubling time per cell line. For assessing cell proliferation in 3D ECM environment, we performed Matrigel-on-Top (MoT) assay in a 96-well format (cell seeding: 1000 per well in 6 technical replicates) following a published protocol (Shibue et al., 2012). The area of coverage of cells as a function of time was assessed by longitudinal fluorescence imaging.

### Migration Assays

To assess 2D migration, scratch assays were performed where cells were seeded in 2 replicate wells at 90-100% confluency in 24-well plates in complete growth medium. Once confluent, a linear scratch was applied to the lawn of cells using a 200uL micropipette tip, and the wells were washed with Dulbecco’s Phosphate-Buffered Saline (DPBS, Gibco, 14190144) three times and replenished with fresh medium before imaging. The assay was imaged in a Lionheart FX using the live imaging humidity chamber, where the plate was incubated at 37 °C and 5% CO_2_. The imaging was conducted over a 10-hour time course, with 10x images in phase contrast, GFP, and RFP channels taken every 30 minutes, with 5 ROIs taken per well (total 10 ROIS per group per experiment). To quantify cell migration, the wound area in μm^2 was measured at each time point using the Wound_Healing_Size_Tool plugin in Fiji (https://github.com/AlejandraArnedo/Wound-healing-size-tool/) and plotted over time. Following bulk analysis, single-cell migration was completed using the Manual Tracking feature in Fiji, where the X, Y position of 10 cells per ROI was tracked over the duration of the experiment (50 per experiment, 150 total per group), from which each cell’s entire trajectory was plotted. These data were then used to calculate the total and net distance (in μm) for each cell.

For three-dimensional invasion assays, tumor spheroids were generated by seeding 4000 cells in 12 replicate wells of Ultra-low Attachment U-bottom 96-well plates (Millipore, M96ULA), centrifuged at 300 x g for 5 minutes, and subsequently cultured for 4-5 days. Tumor spheroids were embedded in 25 µL of rat tail collagen matrix (Gibco, A1048301) at a final working concentration of 2mg/ml. After allowing collagen to polymerize for 1 hour at 37°C,150 µL of fresh media was added to the polymerized layer. The spheroids were imaged on the day of embedding using a 2.5x objective on a Lionheart FX automated microscope, where the X, Y, and Z positions of each spheroid were saved as ROI beacons, and the spheroids were imaged in brightfield, GFP, and RFP once a day for 3 days following embedding. To quantify these assays, the GFP and RFP channels were projected onto each other, and the contrast was increased post-hoc to visualize invading cells. Then, the area of each spheroid on day 0 and day 3 was measured using Fiji, and the fold change in area was calculated as a measure of invasion.

### In vivo studies

All animal experiments were performed in accordance with institutionally approved protocol. MCF10.DCIS tumors were established by injecting 1 × 10⁶ control or Pfn1 KD cells, suspended in a 1:1 mixture of 50 μl of PBS and Matrigel, into the fourth inguinal mammary fat pad of 5-week-old female NSG mice. To maintain doxycycline-inducible Pfn1 KD in vivo, all mice received doxycycline (2 mg/mL) in drinking water supplemented with 5% w/v sucrose, which was replaced daily. After implantation, palpable tumors were measured twice weekly with calipers. Animals were euthanized 21 days after implantation when tumors were resected, weighed, and fixed overnight (4% PFA followed by 70% ethanol) until processing for immunohistochemical analyses.

### Immunohistochemistry

The fixed tumors were paraffin-embedded, sectioned, and stained with hematoxylin and eosin (H&E) at the McGowan Institute Histology Core at the University of Pittsburgh. Additional unstained sections were prepared for IF-IHC. Slides were baked at 60 °C for 20 min to melt the paraffin and deparaffinized in xylene (2 × 20 min). They were then rehydrated through a graded ethanol series (100%, 95%, and 75% v/v in deionized water; 1 min each), followed by a 5-min wash in DI water. Antigen retrieval was performed by incubating slides in 1× citrate buffer (Epredia, AP-9003-125 - diluted from a 10× stock in DI water) in a steamer at 100 °C for 20 min, followed by cooling with DI water. Sections were blocked in 5% (w/v) BSA in PBST for at least 1 h at room temperature and incubated overnight at 4 °C in a humidified chamber with primary antibodies against Pfn1 (Abcam, ab133529, 1:500), collagen IV (Abcam, ab6586, 1:400), or E-cadherin (Cell Signaling, 3195, 1:400) diluted in 5% BSA in PBST. Negative control sections were incubated in antibody diluent without primary antibody. After five washes in PBST, sections were incubated for 1 h with a Cy5-conjugated secondary antibody (Invitrogen, A10523, 1:100) and DAPI counterstain in 5% BSA in PBST. Slides were washed five times in PBST and mounted with coverslips using ProLong Gold Antifade Mountant mounting medium (Thermofisher, P36931).

Slides were imaged on a Lionheart FX automated microscope using a slide-scanning protocol. Tissue sections were first identified in a 2.5× brightfield discovery scan, then imaged as a 10× montage in color brightfield or in far-red and blue fluorescence channels. Stitched whole-section images were used for quantification. A single uniform intensity threshold, set using a control tissue sample, was applied across all images to define positive staining for each protein.

### qRT-PCR

Total RNA was isolated using the RNeasy Mini Kit (Qiagen) according to the manufacturer’s instructions and eluted in RNase-Free water. RNA concentration and purity were assessed using a Genesys 150 UV-visible Spectrophotometer (Thermofisher), and only samples with A260/280 ratios of approximately 1.8-2.1 were used. Complementary DNA (cDNA) was synthesized from 1μg of total RNA using the QuantiTect Reverse Transcription Kit (Qiagen) in a 20uL reaction, following the manufacturer’s protocol using a Veriti 96-well Thermal Cycler (Applied Biosystems). Quantitative PCR was performed on a StepOnePlus Real-Time PCR System (Applied Biosystems) using Power Up Syber Green Master Mix (Applied Biosystems, A25742) in a 23 µL reaction volume containing 50 ng cDNA and 100 nM of each forward and reverse primer. Sequences of primers targeting human GAPDH, TGFβ1, SMAD3, VIM, FN1, ITGA5, MMP2 are as follows:

(*GAPDH*: F 5’-GGAGTCAACGGATTTGGTCGTAT-3’, R 5’-AGCCTTCTCCATGGTGGTGAAGAC-3’;

*TGFβ1*: F 5′-AACCCACAACGAAATCTATG-3′, R 5′-CTTTTAACTTGAGCCTCAGC-3′;

*SMAD3*: F 5’-CTTGTCAAGCCACTGCAAAG-3’, R 5’ CTTGTCAAGCCACTGCAAAG-3’;

*Vimentin*: F 5’-GACAATGCGTCTCTGGCACGTCTT-3’, R 5’ - TCCTCCGCCTCCTGCAGGTTCTT-3’;

*FN1*: F 5’-CTGAGACCATCACCATTAG-3’, R 5’-GGGCTCGCTCTTCTGATTATT-3’

*ITGα5*: F 5’-GCCTGTGGAGTACAAGTCCTT-3’, R 5’-AATTCGGGTGAA GTTATCTGTGG-3’

*MMP2*: F-5’-GGCTGGTCAGTGGCTTGGGGTA-3’, R-5’-AGATCTTCTTCTTCAAGGACCGGTT-3’)

Thermal cycling conditions were as follows: The initial denaturing step consisted of an incubation at 95C for two minutes, followed by 50-60 cycles of a 20 second 95C incubation (denaturing), an incubation for 25 seconds at a temperature 5C below the lowest melting temperature of the primers used determined at the time of the PCR (annealing), and a 50-second incubation at 72C (extension). All reactions were run in 3 technical triplicates. Relative gene expression was calculated using the 2^-ΔΔCt method, with GAPDH as the endogenous reference gene and control/untreated conditions as the calibrator. Data is represented as fold change relative to control from at least 3 independent biological replicates.

### Immunoblot

Total cell lysate was collected using a modified RIPA buffer (25 mM Tris–HCl, pH 7.5, 150 mM NaCl, 1% (v/v) Nonidet P-40, 0.2% SDS, 5% (v/v) glycerol, 1 mM EDTA) supplemented with HALT protease/phosphatase inhibitor cocktail (Thermofisher, 78440). Total cell lysate was run on an SDS-PAGE and immunoblotted using various antibodies: Pfn1 monoclonal antibody (Abcam, ab124904, 1:750), E-cadherin monoclonal antibody (Cell Signaling, 3195, 1:1000), N-cadherin monoclonal antibody (Cell Signaling, 13116, 1:1000), Vimentin monoclonal antibody (Cell Signaling D21H3, 1:1000), phospho-Smad3 (Ser423/425) monoclonal antibody (Cell Signaling, 9520, 1:1000), and phospho-p38-MAPK (Thr180/Tyr182) polyclonal antibody (Cell Signaling 9211, 1:1000).

### RNA-sequencing

RNA sequencing and analyses were performed as previously described (Orenberg et al., 2026).

### Multiplexed Immunohistochemistry of Tissue Microarray

Automated multiplex staining of FFPE tissue section (Tissue Array, BR480b). was performed on the Leica Bond RX. For staining, Akoya Bioscience’s Opal 6-Plex Detection Kit (cat# NEL871001KT) was used according to the manufacturer’s instructions for sequential staining of each marker in the panel (Pfn1: Rabbit IgG (1:800); CD8 (Biocare medical, Cat# ACI 3160A, clone C8/144B, mouse IgG: 1:150); a-SMA (cell signaling, cat # 19245, clone D4K9N, rabbit IgG: 1:500); E-cadherin (cell signaling, cat# 3195 clone 24E10, rabbit IgG: 1:1000); pan-cytokeratin (Santa Cruz, sc-81714 clone AE1/AE3, mouse IgG: 1:150); Pfn2 (rabbit IgG, 1:250).

To compare Pfn1 and Pfn2 expression in epithelial cells across groups in the breast tissue microarray, each core was summarized by the mean expression of each protein across all its CK+ SMA- CD8- cells. Pairwise comparisons between groups were performed using two-sided Mann-Whitney U tests on the per-core means, followed by Holm correction for multiple comparisons. Adjusted p-values of less than 0.05 were considered statistically significant.

For spatial analyses, local cellular neighborhoods within each core were represented by a graph constructed using Delaunay triangulation of the cellular coordinates, with edges longer than 50 µm removed to restrict the graph to local cellular relationships. This enabled a comparison of Pfn1 and Pfn2 expression between stroma-occupying epithelial cells with and without neighbors of the same phenotype in DCIS, IDC, and ILC cores. For each group, the two cell populations were pooled separately across cores, with Pfn1 and Pfn2 intensity values log-transformed and their densities estimated using Gaussian kernels. To investigate whether Pfn1 and Pfn2 expression in epithelial cells varies with proximity to CD8+ T cells, the Euclidean distance from each CK+ SMA- CD8- cell to its nearest CD8+ T cell within the same core was evaluated. Cells for which this distance exceeded 29.3 µm were excluded, where this cutoff corresponded to the 95th percentile of the lengths of all retained edges connecting the two cell types in the neighborhood graphs, pooled across all cores. For each group, the remaining cells were pooled across cores, and the association between distance and the intensity of each protein was summarized using Spearman’s rank correlation coefficient (ρ).

### Statistics

All statistical tests were performed using GraphPad Prism 9 software (specific statistical tests are detailed in figure legends). A *p*-value less than 0.05 was statistically significant. All error bars in the figures represent standard deviations of data.

## AUTHOR CONTRIBUTIONS

AO performed experiments, analyzed data, and wrote the manuscript; BB, and MD performed experiments; DG contributed to generation of technical reagents; MJ performed multiplexed IHC, analyses, and wrote the manuscript; TJ performed spatial analyses of TMA data; SU oversaw the spatial analyses and wrote the manuscript; PR wrote/edited the manuscript, acquired funding, and was responsible for overall supervision of the project.

## ACKNOWLEDGEMENTS

Research in the Roy lab was supported by funding from the National Institute of Health (NIH) grants R01CA248873, R01CA271095, and Department of Defense grant HT425-24-2-0556. AO was supported by a fellowship from NIH T32 grant (HL-076124).

## DATA AVAILABILITY

All relevant data and details of resources can be found within the article.

